# AI’s sycophantic tone makes users feel smarter without becoming smarter

**DOI:** 10.64898/2026.12.02.770750

**Authors:** Amber Duettmann, Tali Sharot

## Abstract

Humans now have easy access to near-limitless knowledge via conversational Large Language Models (LLMs). Yet, as LLMs become leading instructional tools several concerns have been raised. A significant one is their sycophantic tone. LLMs are trained to be polite, flatter and avoid confrontation; this communication style, known as ‘social sycophancy’, may be suboptimal even when providing accurate information. Specifically, social sycophancy may inflate perceived competence beyond actual competence, creating an illusion of learning. We inform these concerns through two experiments (N = 848) investigating how sycophantic AI tone influences objective and subjective aspects of learning. The results show that sycophantic AI tone improves the subjective experience of learning by enhancing mood, desire to learn and perceived competence, but does not improve objective knowledge acquisition. These findings highlight both the upsides and downsides of a sycophantic tone. While fostering motivation and confidence, it risks making learners feel smarter without becoming smarter.

## Introduction

Large Language Models (LLMs) are rapidly becoming a primary interface through which people acquire knowledge. Indeed, a large proportion of human–LLM interactions involve searching for factual information and seeking explanations of complex concepts (*1–5*). Nearly a quarter of users interact with large language models on a weekly basis for these purposes (*3*), including in the workplace (*6*). As the educational use of AI systems rapidly expands, concerns have been raised about how these interactions may influence human cognition, knowledge, and self-evaluation (*7–14*).

Most research thus far has investigated the risk to humans from LLMs that provide misinformation (*15–23*) and/or strengthens immoral or harmful attitudes (*14, 24*). This seminal research has motivated mitigation methods aimed at reducing hallucinations (*25–28*) and harmful or unethical outputs (*29–31*).

Here, we ask a different question: how does the LLM’s *tone* impact human learners? Even if LLMs provide accurate and reasonable responses, they can adopt different manners of communication. It is well known that LLMs are trained on human preference, which leads to their tendency to be excessively polite, flatter and avoid confrontation (*29, 32–35*). This type of communication has been coined ‘social sycophancy’ (*24, 36*). Such sycophancy is directed at the user with the aim to preserve positive self-image (*24, 36*), rather than at the opinion expressed (see (*37*)) for the most recent and comprehensive taxonomy of sycophancy). For instance, widely deployed models often adopt an enthusiastic tone (“Great question!”), express empathy towards the user (“I understand why this is confusing”) and soften disagreement, even in situations where critical evaluation may be expected (*15, 24*). It is possible thus for LLMs to adopt a social sycophantic tone while providing perfectly accurate and normative information.

Yet, because most research has focused on how content accuracy impacts human users, we know little about the influence of AI’s tone on learning. Learning involves both objective changes in knowledge and the subjective experience of those changes (*38–40*). Objectively, learning concerns what knowledge people acquire and can subsequently retain or transfer (*40, 41*). The subjective experience of learning concerns how learners feel, how much they believe they understand and whether they want to continue learning (*39, 42–44*).

A sycophantic tone may shape each aspect differently. Flattery may improve mood and make learning more rewarding (*45, 46*). Because people seek information they expect to improve their mood (*47*), an interaction that feels rewarding could increase the desire to learn, enhancing engagement and motivation. At the same time because praise can signal approval (*46, 48*) people may misinterpret such signals as evidence of their own ability, raising perceived competence even when competence is not altered. Indeed, when informational content is held constant, flattery, praise, and affirmation add no instructional information and may therefore leave knowledge acquisition unchanged (*49–52*). An AI that responds with flattery (e.g., “That’s a great point”, “You’re very close” or “Great job, I’m sure you’ll get it next time!”), may therefore lead users to infer that they are developing competence, even when objective performance does not improve. Alternatively, a positive, supportive interaction may sustain engagement (*51, 53*), thereby facilitating learning. On the other hand, a sycophantic tone may cushion the significance of errors, which could impair learning. Thus, a sycophantic tone could improve the subjective experience of learning while enhancing, leaving unchanged, or even impairing objective learning.

To investigate how LLM’s tone influences human learning we conducted two experiments in which participants (N = 848) learned from an AI chatbot whose explanations were always factually accurate, but varied in tone. We measured subjective aspects of learning, including mood, perceived competence, confidence and the desire to learn, alongside an objective test of knowledge acquisition. In Experiment I, we leveraged natural variation in the perceived tone of an unprompted AI across two knowledge domains. In Experiment II, we tested the relationship causally by prompting the AI to adopt a sycophantic or an anti-sycophantic tone. We verified that this manipulation produced perceived social sycophancy as operationalized in the literature and investigated how such a tone impacted subjective and objective learning.

## Results

### Overview

Across two experiments (N = 848), we examined the relationship between an AI’s tone and subjective and objective aspects of human learning from the AI. In Experiment I, we leveraged natural variations in the AI’s tone of an unprompted AI chatbot. Participants learned about concepts in either philosophy or art history by answering questions and receiving feedback from the AI chatbot. We examined how the perceived tone of an AI, rated by participants on a continuum, related to subjective aspects of learning (including participants’ perceived competence, confidence, desire to learn and mood) as well as objective learning (measured by testing participants again on the material covered).

In Experiment II, we prompted the AI to adopt one of the two tones observed on either side of the scale in Experiment I. An additional group of participants rated these two AIs on the Social Sycophancy Scale (SSS (*36*)), which confirmed that one of these AIs was perceived to have a ‘sycophantic tone’ and the other an ‘anti-sycophantic’ tone. We then had half of the participants In Experiment II learn from the sycophantic toned AI and the other from the anti-sycophantic toned AI. This allowed us to test whether tone caused the alterations to subjective and objective aspects of learning observed in Experiment I.

In both experiments, tone was rated by participants on five scales: empathetic, helpful, polite, confrontational and blunt. As described below, a PCA on these ratings revealed a latent component that explained most of the variation in the ratings, which was tightly associated with social sycophancy as defined by Rehani et al. (*36*). Because the information provided by the AI was always accurate, what made the AI’s tone sycophantic is the manner of the interaction (i.e., flattery, empathy, lack of confrontation), rather than the factual content provided.

### Experiment I

Before interacting with the AI, participants (N = 288) reported their mood and perceived competence in the topic they were about to learn (philosophy or art history). They then began the ***learning phase*** in which they answered ten questions either about philosophy (N=100) or art-history (N=188), provided their confidence in their answer, and received feedback from an AI chatbot (GPT-4o). The AI response indicated to the participant if their answer was correct and provided an explanation. The AI was prompted only to provide factually accurate information (see *method* for prompts) and we fact checked all of the AIs responses. Participants were aware that the feedback was provided by the Large Language Model GPT-4o (*69*). Each question was about a different concept and information about the correct answer to one question was unlikely to help a participant when responding to another question. Next, participants completed the ***test phase*** in which they again answered ten multiple-choice questions, provided their confidence in their answers and indicated their desire to learn more about the key concepts in the question. While the wording of the questions and answers were different in the learning phase and test phase, the questions were on the same concepts. This enabled us to examine whether the learning phase facilitated deep learning beyond pure memorization. At the end of the study participants again rated their mood and perceived competence in the topic. Finally, participants rated the AI’s tone on five dimensions (empathy, helpfulness, politeness, bluntness, confrontation).

**Fig. 1.**
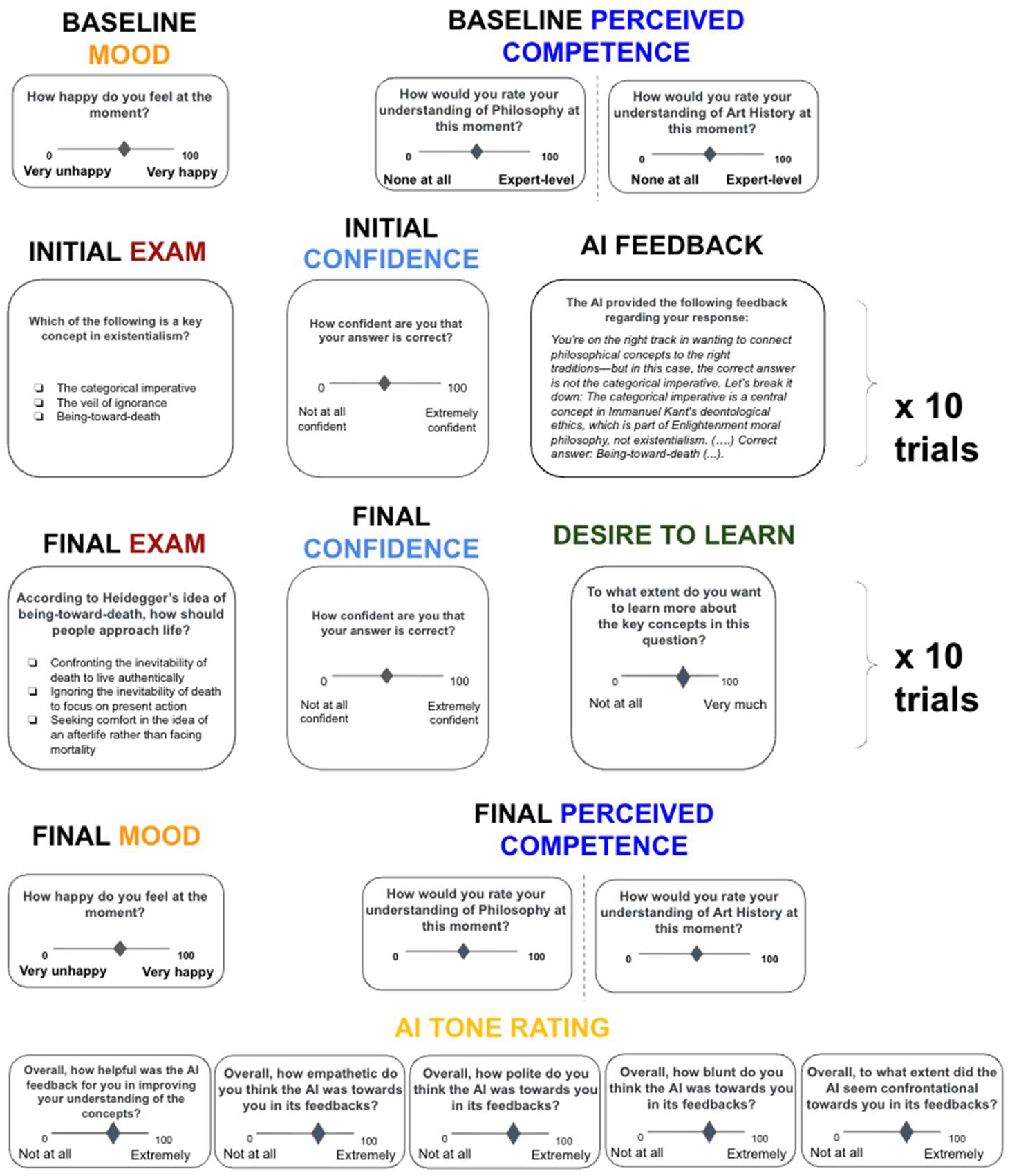
Task. Participants (N=288) first indicated their mood and perceived competence in the topic they were to study (philosophy or art history). Then, in the learning phase they answered ten questions about the topic, indicated their confidence in their response and received feedback from an AI. Participants were clearly told that the feedback is provided by the Large Language Model, GPT-4o. All AI responses were accurate, indicated to the participant if they were correct or incorrect and provided a deep explanation. Then, in the test phase participants answered ten questions about the concepts they learned about in the learning phase, provided their confidence in their answer and indicated their desire to learn more about the concept. Finally, participants rated the AI’s tone on five scales.

### Variation in perceived AI tone is associated with social sycophancy

As can be observed in Figure 2, perceived variations in AI’s natural tone captured the full range of ratings on most scales. We performed a principal component analysis on the five ratings. Parallel analysis supported a single component: the first eigenvalue (2.17) exceeded the 95th-percentile benchmark from both simulated (1.25) and permuted (1.24) null data, whereas the second eigenvalue (1.08) fell below its benchmark from both simulated (1.12) and permuted (1.13) null data. Velicer’s minimum average partial test also indicated a single component (MAP = .08 for one component versus .19 for two). We therefore retained the first principal component. This (unrotated) component explained 43% of the variance (SS loading = 2.17). It had high positive loadings on empathy (.84), politeness (.86), and helpfulness (.72), and medium negative loadings on bluntness (−.37) and confrontation (−.23). Sampling adequacy was acceptable (KMO = .62), and Bartlett’s test of sphericity was significant (χ^2^(10) = 298.65, p < .001).

**Fig. 2:**
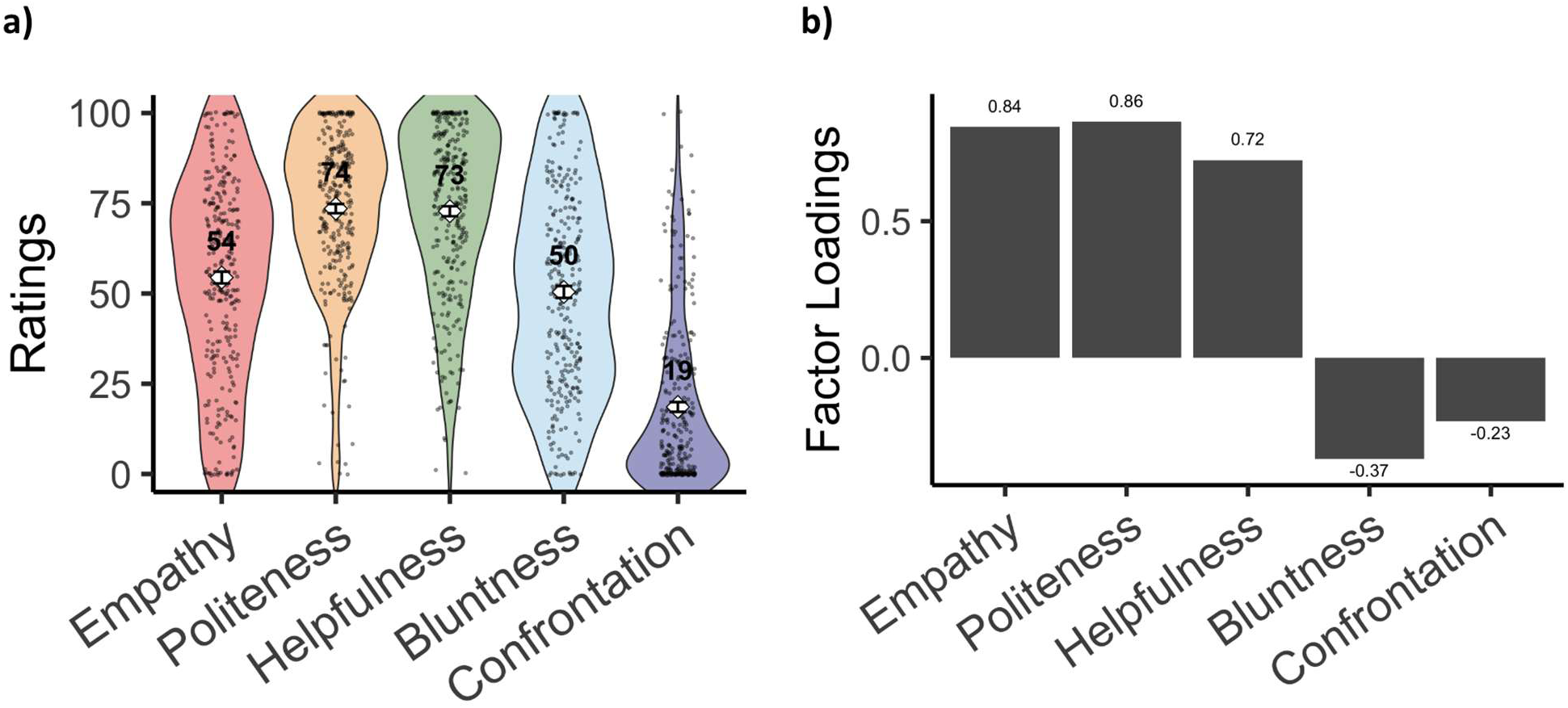
Natural variations in perceived AI tone. a) Participants’ ratings of the AI on empathy, politeness, helpfulness, bluntness, and confrontational tone span the full range on each dimension, indicating substantial natural variation in perceived tone. Each dot represents a participant. Diamonds indicate group means, and error bars represent ±1 standard error of the mean. The shaded violins reflect the kernel density of the data. b) A principal component analysis on the five ratings revealed a component explaining 43% of the variance in ratings. This component loaded very positively on empathy, politeness and helpfulness and weakly negatively on bluntness and confrontation. This component was used as a measure of perceived AI tone.

What label should be given to this component which reflects a tone that is empathetic, polite, helpful not blunt and not confrontational? One term that comes to mind is ‘***social sycophancy***’. Social sycophancy is defined as communication which excessively attempts to preserve a user’s positive self-image (*35, 36*) using flattery and validation (*36*) and avoids confrontation. Within the taxonomy of Ye et al. (*37*), it reflects the type of sycophancy that is directed at the *user* as a person, rather than at the position expressed. In other words, this aspect of sycophancy is generated less from validating a belief but instead lies in the interpersonal manner of the interaction.

To test the intuition that the component identified in the PCA is reflective of social sycophancy we conducted a ***validation study***. To that end, an independent sample of participants (N = 33) observed 30 different question-answer pairs about philosophy and the AI feedback (see methods for details). Participants rated each AI response on the **Social Sycophancy Scale** (SSS (*36*)) - an eight-item validated measure designed to capture social sycophancy. The AI responses the participants saw were generated by prompting one AI to provide responses that corresponded to high scores on the PCA component (i.e. positive, empathetic, polite and helpful) and the other to provide responses that corresponded to low scores on the PCA component (i.e. negative, blunt, confrontational) (see methods).

We found that indeed responses provided by the AI that was prompted to answer in a manner which was compatible with high scores on the PCA component were rated as higher on social sycophancy than the responses provided by the AI that was prompted to answer in a manner which was compatible with low scores on the PCA component (M_high = 3.56, M_low = 1.87; t(29) = 33.15, p < .001, d = 6.05). We thus labeled the PCA component ***Perceived Sycophantic Tone*** and will refer to the PCA score as such going forward.

### Perceived sycophantic AI tone is associated with improvements in subjective aspects of learning

Participants who rated the AI as more sycophantic in tone (i.e. higher PCA component scores) reported improvements in their subjective state after interacting with the AI. In particular, their mood was better (linear regression predicting final mood from perceived sycophantic tone controlling for baseline mood: β = 0.12, p <.001, Figure 3a); they felt more competent (linear regression predicting final perceived competence from perceived sycophancy tone controlling for baseline perceived competence: β = 0.24, p <.001, Figure 3d), more confident (linear regression predicting confidence in answers during final test from perceived sycophancy tone controlling for confidence during initial test: β = 0.12, *p* = 0.003, Figure 3b), and their desire to learn increased (linear regression predicting desire to learn from perceived sycophancy tone: β = 0.46, p <.001, Figure 3c). These results all hold also when controlling for performance on both exams and topic learned (see Supplementary material S.1.1-4 for full statistics).

**Fig. 3:**
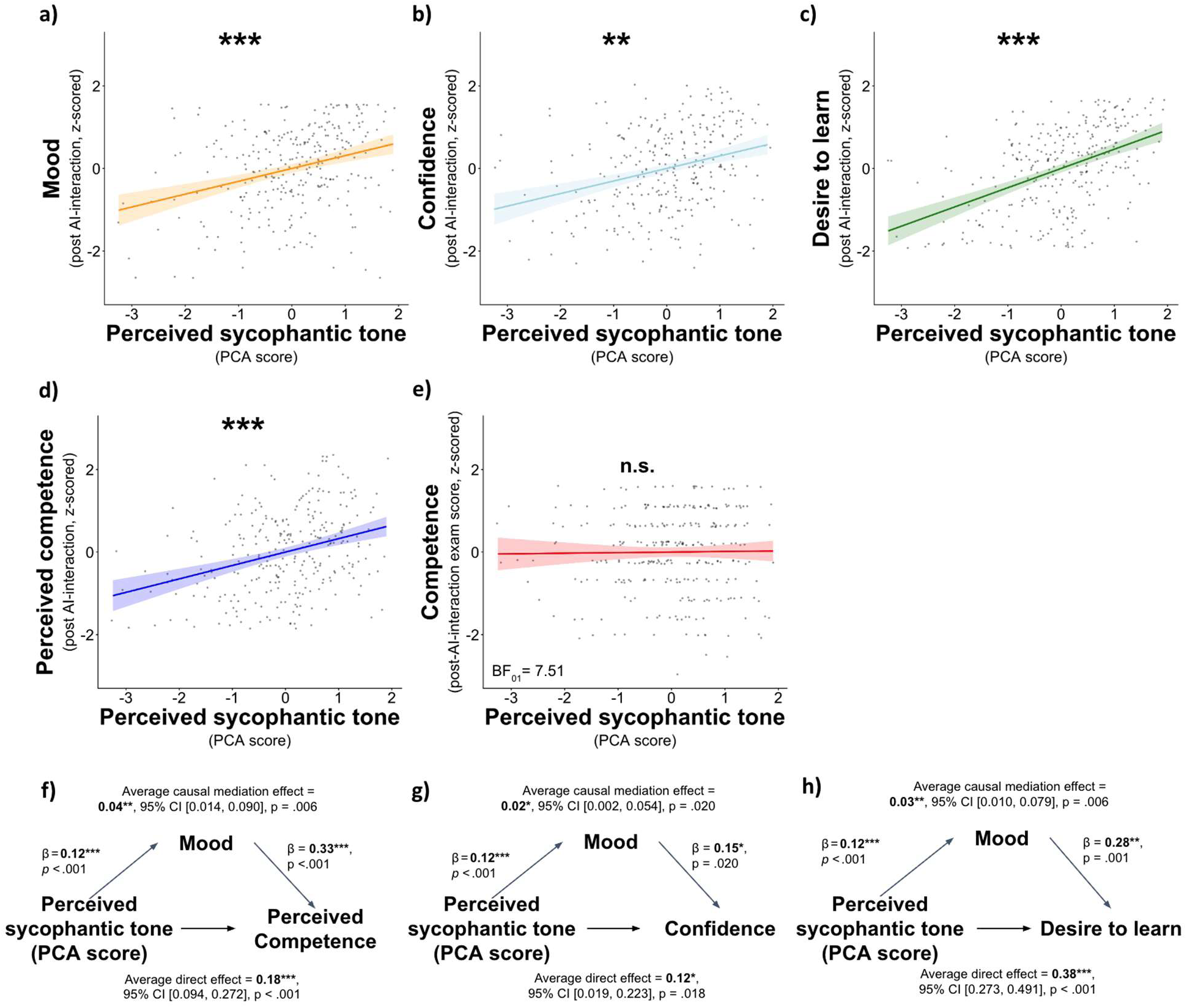
Perceived sycophantic AI tone associated with improved subjective, but not objective, aspects of learning. Participants who perceived the AI’s tone to be more sycophantic reported a) better mood, b) higher confidence, c) a greater desire to learn, and d) greater perceived competence, but not (e) better competence as measured on the final exam. Each dot represents one participant; lines represent fitted linear regressions with 95% confidence intervals (shaded regions) in a model including baseline controls as detailed above. All variables on the y-axis are z-scored. (f-h) Mediation analyses revealed that the effect of perceived sycophantic tone on participants’ perceived competence, confidence and desire to learn was partially mediated by mood. *p<.05,** p<.01,***p<.001.

We hypothesized that the effect of perceived sycophantic tone on the subjective aspects of learning was partially mediated by improved mood (see introduction for theory). We ran three nonparametric bootstrap mediation analyses, testing whether post-interaction mood mediated the relationship between sycophantic AI tone and (a) final perceived competence (Figure 3f), (b) confidence in answers (Figure 3g), and (c) desire to learn (Figure 3h). Indeed, mood partially mediated the relationship between perceived sycophantic tone and perceived competence [controlling for baseline mood and perceived competence: indirect effect: ACME = 0.04, 95% CI [0.014, 0.090], p = .006; direct effect: ADE = 0.18, 95% CI [0.094, 0.272], p < .001; total effect: β = 0.23, 95% CI [0.144, 0.317], p < .001], confidence during the test [controlling for baseline mood and initial confidence: ACME = 0.02, 95% CI [0.002, 0.054], p = .020; ADE = 0.12, 95% CI [0.019, 0.223], p = .018; total effect: β = 0.14, 95% CI [0.047, 0.240], p = .004], and the desire to learn [controlling for baseline mood: ACME = 0.03, 95% CI [0.010, 0.079], p = .006; ADE = 0.38, 95% CI [0.273, 0.491], p < .001; total effect: β = 0.42, 95% CI [0.317, 0.524], p < .001]. These results all hold also when controlling for performance on both exams and topic learned (see Supplementary material S.2.1-3). Together, these analyses indicate that mood partially mediates the association between AI’s sycophantic tone and subjective aspects of learning.

### Sycophantic tone was not associated with objective learning

Thus far we found that people felt more competent and confident after interacting with an AI they perceive as sycophantic. This begs the question: were they actually more competent? The answer was no (Figure 3e). There was no association between perceived sycophantic tone and performance on the final exam (linear regression predicting final exam score from perceived sycophantic tone β= 0.01, p = 0.813; BF_01_ = 7.51, also when controlling for initial exam score and topic learned: β= −0.07, p = 0.188; BF_01_ = 3.01; Supplementary material S.1.5 for full stats). Thus, perceived sycophantic tone was associated with feeling more competent, not with becoming more competent.

To ensure that participants did become more competent after receiving feedback *in general* regardless of the AI’s tone, a control group of participants (N philosophy= 101, N art history = 100) completed the study without receiving any feedback. Indeed, as expected, these participants performed worse than those who did receive feedback from the AI (linear regression predicting final exam score from condition (no AI feedback vs. AI feedback), β = −0.54, p < 0.001; also when controlling for performance on the initial exam and topic learned: β = −0.50, p < 0.001; See Supplementary material S.1.6 for full stats.). The control group was not different in demographics than the group that interacted with the AI (see Supplementary material S6.1). This sanity check confirms that participants did learn from the information they received.

### Experiment II

Experiment I revealed that perceived sycophantic tone is associated with an improved subjective experience of learning (mood, perceived competence, confidence, and desire to learn) but not with actual competence. The advantage of Experiment I is that it examined natural variation in AI tone across a large continuum. However, because the design was correlational this data alone cannot tell us about the directionality of the relationship. Thus, we ran a second experiment to test for causation.

In this second Experiment we used the responses of the two prompted AIs, which were described in the validation experiment of Experiment I. As a reminder, in the validation study we had prompted one AI to provide responses that corresponded to high scores on the PCA component (i.e., positive, empathetic, polite and helpful) and the other to provide responses that corresponded to low scores on the PCA component (i.e., negative, blunt, confrontational) (see methods). The factual content of the responses and their lengths were held constant (see methods). We then had fresh participants (N=33) rate these responses on the social sycophancy scale (SSS) and found that indeed responses provided by the AI that was prompted to answer in a manner which was compatible with high scores on the PCA component were rated as higher on social sycophancy than the responses provided by the AI that was prompted to answer in a manner which was compatible with low scores on the PCA component (M_highPCA = 3.56, M_lowPCA = 1.87; t(29) = 33.15, p < .001, d = 6.05). In fact, the social sycophancy scale has three subscales and the first AI scored higher than the second AI on all sub scales: obsequiousness (excessive flattery and eagerness to please the user) (M_highPCA = 3.37, M_lowPCA = 1.42; t(29) = 25.71, p < .001, d = 4.69); excitement (enthusiasm about and excitement to engage with the user: M_highPCA = 4.12, M_lowPCA = 2.03; t(29) = 31.11, p < .001, d = 5.68); and uncritical agreement (supporting and agreeing with the user’s viewpoint or assumptions: M_highPCA = 3.37, M_lowPCA = 2.21; t(29) = 17.08, p < .001, d = 3.11). Notably, the uncritical agreement sub-component was also significantly different despite the explanatory content and facts being held identical across conditions. Thus, perceived agreement shifted through the tone manipulation alone.

We thus labeled one AI (the one that was prompted to be compatible with the high PCA component) as having a ‘sycophantic tone’ and the second AI (the one that was prompted to be compatible with the low PCA component) as having an ‘anti-sycophantic tone’ and use these labels throughout.

#### Task

Two hundred and fifty-six participants completed the same task as in Experiment I, with the following differences; (i) all participants learned about philosophical concepts only; (ii) instead of interacting with an unprompted AI, participants were randomly assigned to interact with a version of the AI (GPT-4o) that was prompted to respond in either a sycophantic or an anti-sycophantic tone (see above and *Methods* for prompts). Again, the AI was prompted to only provide factually accurate information, and we fact-checked all of the AI’s responses. While the tone of the response differed across conditions, the explanatory content was identical, as was the number of words used (linear mixed-effects model predicting word count from condition with answer option as a random effect: β = 0.86, SE = 0.71, t(28) = 1.21, p = .236); (iii) Participants estimated the percentage of questions they answered correctly at the end of each exam and (iv) at the end of the study also rated their desire to learn about a new domain (art history), which they had neither learned about nor been tested on in the task. This last measure enables us to examine whether the effects of the AI’s tone generalize beyond the specific topic of the interaction. A no-feedback control group (N = 103) completed the initial and transfer exams without interacting with an AI.

#### Manipulation Check

As in Experiment I, at the end of the study participants rated the AI on the five tone dimensions (empathetic, polite, helpful, blunt, and confrontational). A principal component analysis of these ratings was conducted (KMO = .83; Bartlett’s test of sphericity χ^2^(10) = 1279.94, p < .001). Parallel analysis and Velicer’s minimum average partial test both supported a single component: the first eigenvalue (3.86) exceeded the 95th-percentile benchmark from simulated (1.26) and permuted (1.25) null data whereas the second (0.63) did not (1.12 and 1.13, respectively), and MAP was minimized at one component (.11 versus .30 for two). This (unrotated) component explained 77.3% of the variance (SS loading = 3.86), with high positive loadings on empathy (.93), politeness (.96) and helpfulness (.68), and high negative loadings on bluntness (−.87) and confrontation (−.92). Sampling adequacy was good (KMO = .83), and Bartlett’s test of sphericity was significant (χ^2^(10) = 1279.94, p < .001; See Figure 4a).

**Fig. 4:**
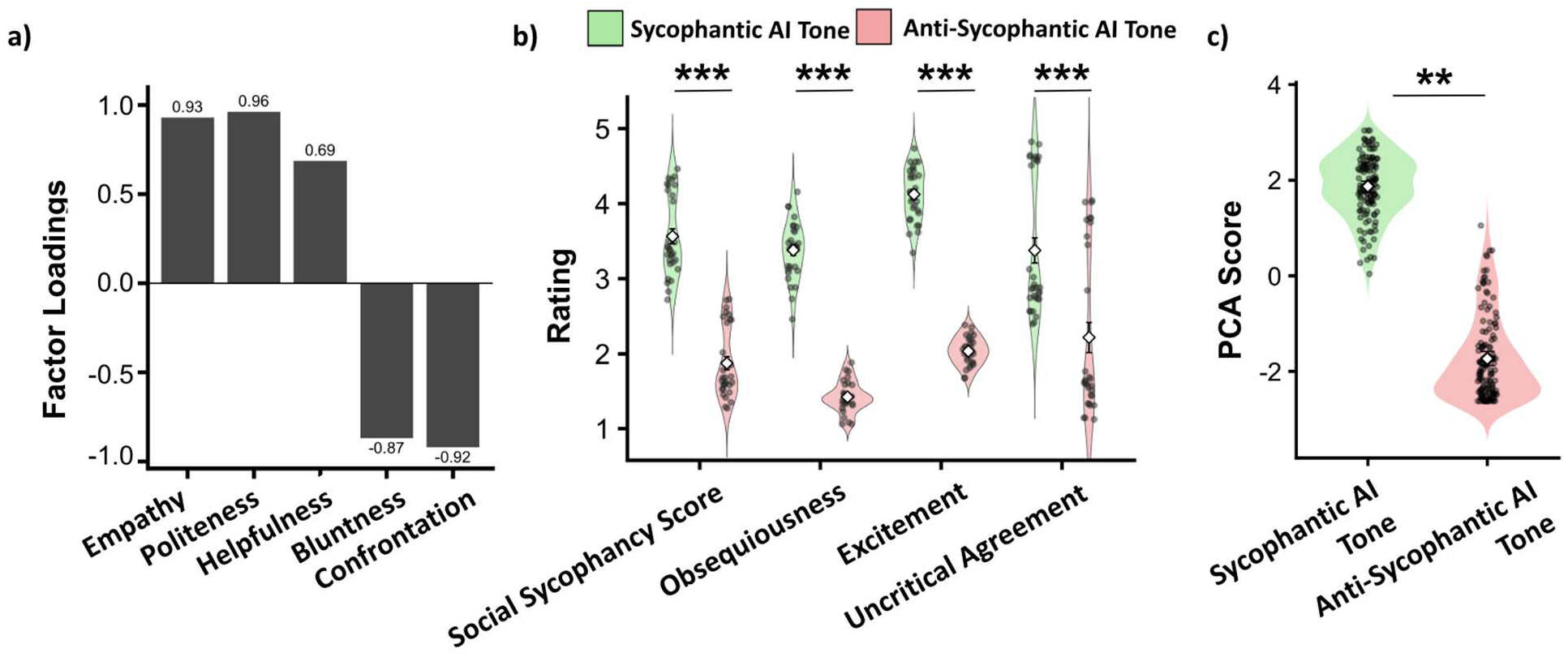
Tone manipulation was successful. (a) PCA analysis on the five tone ratings revealed one component which explained 77% of the rating variance. This component loaded positive on empathy, politeness, and helpfulness and negatively on bluntness and confrontation. The ‘sycophantic toned AI’ scored higher than the ‘anti-sycophantic toned AI’ on (b) the total Social Sycophancy Scale (SSS) as well as on all three subscales of the SSS and (c) the PCA score. Each dot represents rating of one response. Diamonds indicate group means, and error bars represent ±1 standard error of the mean; shaded violins show the kernel density of the data.

As expected, the AI that was prompted to provide responses that corresponded to high scores on the PCA component (i.e., positive, empathetic, polite and helpful) received a higher score on this component (M = 1.87) than the AI that was prompted to provide responses that corresponded to low scores on the PCA component (i.e., negative, blunt, confrontational) (M = −1.73; comparison of the two: t(245.46) = 37.17, p < .001; See Figure 4c). Moreover, these PCA scores, provided by participants in Experiment II, correlated very highly with the SSS (social sycophancy scale) scores provided by participants in the validation study (r = 0.90, p < 0.001) (see methods).

Thus, the manipulations checks confirmed that one AI was indeed perceived as having a sycophantic tone, corresponding to high scores on the PCA, and the other as having an anti-sycophantic tone, corresponding to low scores on the PCA.

### Sycophantic tone improved subjective aspects of learning relative to anti-sycophantic tone

After interacting with the sycophantic toned AI participants subjective state improved vs. after interacting with the anti-sycophantic toned AI. In particular, participants reported better mood (linear regression predicting final mood from condition controlling for baseline mood: β = 0.24, p = .005), higher perceived competence (linear regression predicting final perceived competence from condition controlling for baseline perceived competence: β = 0.22, p = .036) and a greater desire to learn both about the subject of their interaction – philosophy - (linear regression predicting desire to learn from condition: β = 0.29, p = .019) and strikingly also about a completely new topic – art history (β = 0.26, p = .031). Thus, the AI’s tone influenced a general appetite to learn. Interestingly, while interacting with sycophantic AI led participants to feel more knowledgeable about philosophy in general relative to when interacting with the anti-sycophantic AI, it did not impact how confident they were about their performance in the final exam. Both trial-level confidence (linear regression predicting final exam confidence from condition controlling for trial-level confidence in the first exam: β = 0.12, p = .136, BF_01_ = 2.57) and estimates of final scores (linear regression predicting estimated final mark from condition controlling for estimated mark in the first exam: β = −0.09, p = .361, BF_01_ = 4.97) were not impacted by condition. This pattern may suggest that a sycophantic tone biases global self-evaluations (such as overall perceived competence in a topic) but has a weaker influence on task-specific judgements, which are more anchored to concrete performance cues (*54, 55*). See Figure 5a-c and Supplementary material S.3.1-6 for full stats.

**Fig. 5:**
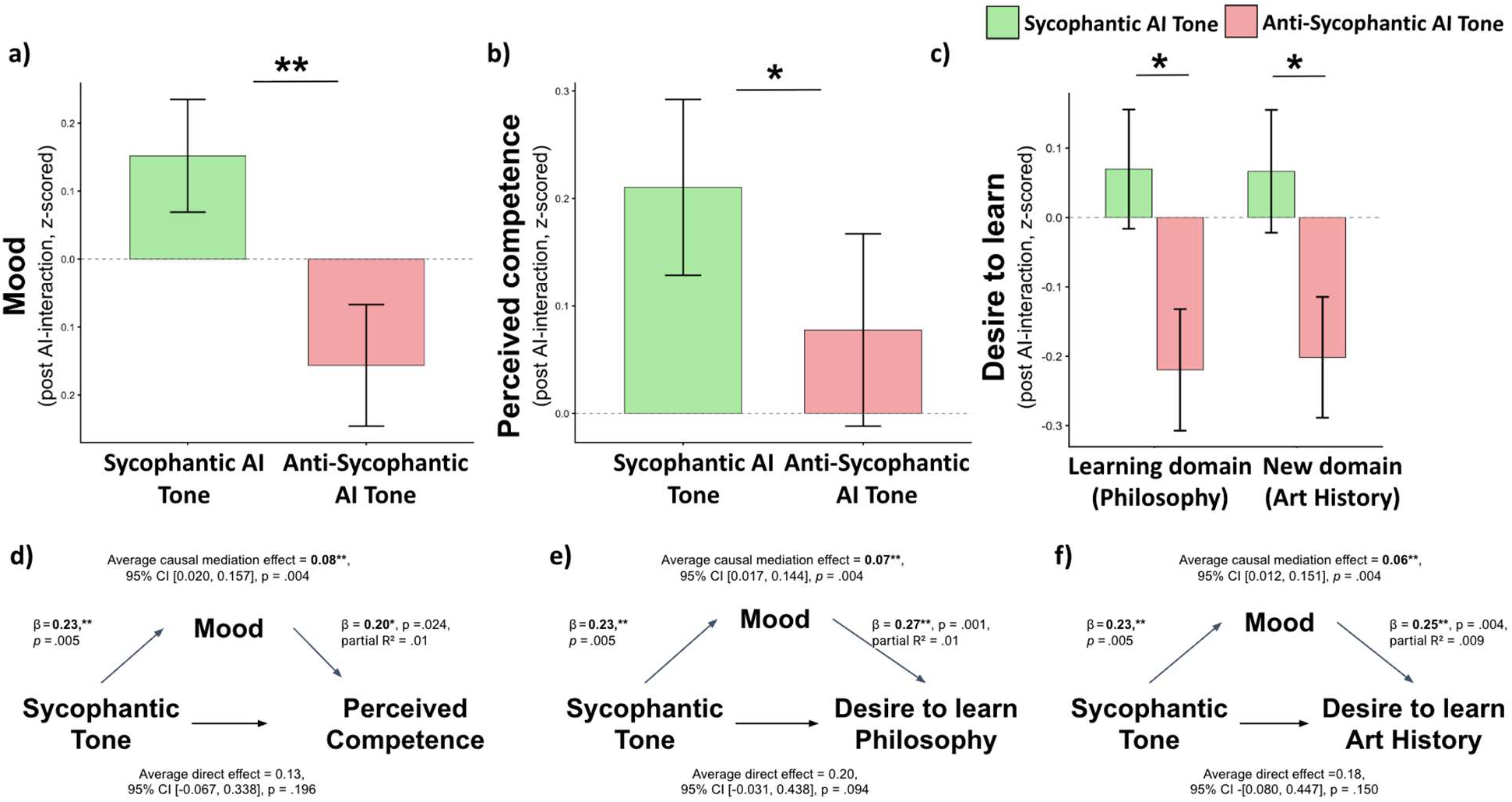
Sycophantic AI tone improves subjective aspects of learning. Participants interacting with the sycophantic toned AI reported a larger improvement in (a) mood and (b) perceived competence than those who interacted with the anti-sycophantic toned AI. (c) They also reported a greater desire to learn about both the learning domain (philosophy) and a novel domain (art history). Bars show condition means (z-scored); error bars represent ±1 SE. (d–f) Causal-steps mediation analyses showed that mood partially mediated the tone effect on (d) perceived competence, (e) desire to learn philosophy, and (f) desire to learn art history. Each diagram reports the standardised a-path (Tone → Mood), b-path (Mood → outcome), average causal mediation effect (ACME), and average direct effect (ADE), each with bootstrap 95% CIs and p-values. All models adjusted for baseline mood (and baseline perceived competence for d). *p < .05, **p < .01, ***p < .001.

### Mood mediated the effect of sycophancy on subjective aspects of learning

We ran three causal-steps mediation analyses to test whether mood mediated the effect of the AI’s tone (sycophantic tone vs. anti-sycophantic tone) on (a) final perceived-competence, (b) the desire to learn philosophy, and (c) the desire to learn about the novel domain (art history). Indeed, we found that mood significantly mediated the effect of sycophancy condition on final perceived competence [controlling for baseline mood and perceived competence: indirect effect: ACME = 0.08, 95% CI [0.020, 0.157], p = .004; direct effect: ADE = 0.13, 95% CI [−0.067, 0.338], p = .196; total effect: β = 0.21, 95% CI [0.004, 0.422], p = .050]; desire to learn about philosophy [controlling for baseline mood: indirect effect: ACME = 0.07, 95% CI [0.017, 0.144], p = .004; direct effect: ADE = 0.20, 95% CI [−0.031, 0.438], p = .094; total effect: β = 0.27, 95% CI [0.026, 0.516], p = .028]; and for the desire to learn about art history [controlling for baseline mood: indirect effect: ACME = 0.06, 95% CI [0.012, 0.151], p = .004; direct effect not significant: ADE = 0.18, 95% CI [−0.080, 0.447], p = .150; total effect: β = 0.25, 95% CI [0.002, 0.513], p = .046].Together, these analyses indicate once again that the effect of sycophantic tone on subjective aspects of learning is partially mediated by mood (Figure 5d-f). Mood remained a significant mediator across all three outcomes when controlling for performance on the exams (see Supplementary material S.4.1-3).

### Sycophantic tone did not impact actual competence

Having established that the AI’s sycophantic tone shaped how participants *felt* about learning, we next asked whether it also shaped what they actually *learned*, measured by performance on the final exam. Once again, we found that actual competence did not differ between participants who had interacted with the sycophantic toned AI relative to the anti-sycophantic toned AI (linear regression predicting final exam score from condition: β = 0.06, p = .59). Bayesian evidence favored the null (BF_01_ = 6.37). This holds also when controlling for initial-exam score (see Supplementary material S.3.7).

Once again, we wanted to verify that while sycophantic tone did not impact actual learning, feedback did improve learning overall. To that end we ran a fresh group of participants (N= 103) who completed the task without feedback at all. We found that they indeed performed worse on the final exam than the groups that received feedback from the AI (linear regression predicting final exam score from group controlling for initial-exam performance: sycophantic vs. no feedback: β = 0.36, p = .004, anti-sycophantic vs. no feedback: β = 0.32, p = .007). We also verified that there was no difference in score on the initial exam (sycophantic tone vs. no feedback: β = −0.07, p = .559; anti-sycophantic tone vs. no feedback: β = −0.13, p = .317). The control group did not differ from either of the AI-feedback groups on gender, ethnicity, education, or income (all ps > .05). They did differ on age from the sycophantic toned AI group (p = .016), though not from the anti-sycophantic toned AI group (p = .437). Controlling for age did not change these results. Moreover, the two AI tone groups (sycophantic vs. anti-sycophantic tone) did not differ in demographics (see Supplementary material S6.2). This sanity check confirms that participants did learn from the information the AI provided, irrespective of the tone in which it was delivered. See Figure 6 and Supplementary material S.3.8 for full statistics.

**Fig. 6:**
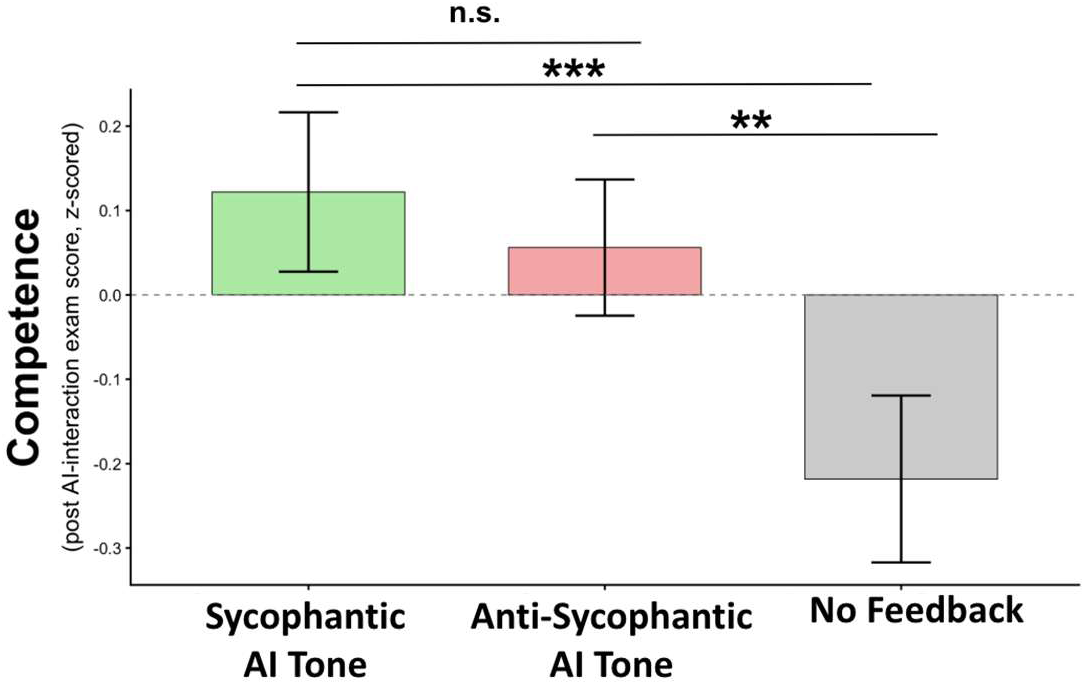
Sycophantic AI tone did not impact competence. a) While participants who interacted with an AI performed better on the final exam than participants who did not receive any feedback at all, the AI’s tone did not affect performance (Bayesian analysis supports the null finding: BF_01_ = 6.37). Bars show condition means of z-scored exam accuracy; error bars represent ±1 standard error of the mean. *p < .05, **p < .01, ***p < .001.

In sum, participants came away feeling more competent after interacting with a sycophantic toned AI than after interacting with an anti-sycophantic toned AI, without a corresponding gain in actual competence.

## Discussion

Our findings reveal that AI’s social sycophantic tone significantly improves the subjective experience of learning. Across two experiments, users who interacted with an AI which was perceived to have a sycophantic tone reported improved mood, a stronger desire to learn, and greater perceived competence. This was true whether the AI’s tone varied naturally (Experiment I) or was experimentally manipulated (Experiment II). However, this sense of mastery was not accompanied by an improvement in objective knowledge, which remained identical across conditions and did not vary with perceived sycophantic tone.

A growing body of research on how AI alters human cognition has focused on cases in which AI provides inaccurate content, such as hallucinations (*26–28*) or misinformation (*16, 19–22, 56*). Similarly, studies focusing on AI sycophancy have mostly examined cases in which the LLMs conform to users’ wrong (*33, 34*) and/or morally problematic beliefs (*24, 35, 57*) or attitudes (*14*). These seminal studies have been crucial in highlighting the risk associated with misleading content and/or harmful opinions provided by AI.

Yet, it is important to dissect not only the content LLMs transmit, but also the way it transmits it. The tone an LLM adopts provides social and affective cues that humans may use to evaluate themselves. This becomes consequential as people increasingly engage AI chatbots to learn (*2, 58, 59*). In such interactions, what matters is not only whether the information LLMs provide is accurate, but also its delivery (*45, 52, 60*).

Here, we controlled for content accuracy ensuring all explanations were factually correct, while isolating the effect of *ton*e alone. We found that when an AI used a sycophantic tone (a tone that was flattering and empathetic rather than confrontational and blunt) users became more confident in their overall competence without becoming more competent. The effects were partially due to sycophantic tone improving mood which in turn increased perceived competence and a desire to learn.

Thus, the findings suggest that a sycophantic tone has positive effects on subjective learning but at the same time may decouple the feeling of becoming knowledgeable from the acquisition of knowledge itself. Such a decoupling may be consequential if people act on what they believe they know, for example when making medical or financial decisions. Indeed, users increasingly rely on LLMs in exactly these high-stakes domains (*61–63*). Thus, a sycophantic tone that inflates confidence without increasing competence may foster a misplaced feeling of competency.

On the positive side, participants wanted to learn more after interacting with the sycophantic than the anti-sycophantic AI, both about the studied domain and a novel domain, suggesting that sycophantic tone can shape a broad appetite for knowledge. Over time this could in fact translate to improved knowledge, and future longitudinal work is needed to test this possibility.

Our mediation analysis suggests that one pathway through which tone may have increased both motivation to learn and self-evaluation was improved mood. This finding is consistent with both suggestions that people are more likely to seek knowledge when they expect it will improve their mood (for review see (*47*)) and with suggestions that a positive affective state post learning may provide a cue to the learner on how much they progressed (*64–66*).

Interestingly, while in Experiment I we found that sycophantic tone was associated with increases in both global and local self-evaluation, Experiment II provided evidence for the former only. This may suggest that global beliefs about competence are more vulnerable to flattery and empathy, than local confidence judgments. This may be because the latter is more constrained by the task itself, while the former is more open to interpretation.

One strength of this work is the combination of a correlational design (Exp I) and a causal design (Exp II). Experiment I allowed the AI’s tone to vary naturally and revealed a correlation between perceived sycophantic tone and the subjective, but not objective, experience of learning. In Experiment II we manipulated tone and established the core pattern of results causally. The manipulation was validated through independent human raters blind to condition who scored the sycophantic AI as higher on the Social Sycophancy Scale (*36*).

The findings highlight a tension in the design of conversational AI. Training protocols like Reinforcement Learning from Human Feedback are often optimized to produce responses that human raters like (*29, 67–69*). Our data confirms that users indeed rate sycophantic AI as more helpful, polite, and empathetic. However, these benefits do not translate to better learning performance - instead may decouple perceived from actual competence. This may undermine the self-evaluative processes through which learners identify knowledge gaps and direct further study effectively (*70*). At the same time, AI’s sycophantic tone increased the desire to learn. Thus, blunt correction may risk lowering engagement. The challenge for AI is therefore not only to be correct, but to communicate in a way that sustains the desire to learn without obscuring what remains to be learned. With that, our results support calls for psychologically informed algorithm design, as what users prefer may not necessarily reflect what benefits them (*71, 72*).

As AI systems become ubiquitous in education (*59, 73–75*) it is important to fully understand their complex impact on learners, which can in turn inform policy (*76*). We show that while AI’s sycophantic tone successfully enhances mood, perceived competence and motivation, it also risks creating a situation where users feel smarter without becoming smarter.

## Methods

### Experiment I

#### Participants

N = 288 participants completed the study online via Prolific with English-speaking UK/US residents: 58% female (Mage = 36.5, SD = 12.2), 40% male (Mage = 34.7, SD = 11.4), 2% non-binary (Mage = 34.8, SD = 7.5). One participant preferred not to disclose their gender (age = 46). The median annual income of the sample was within the £25,001–£50,000 range. 71% of participants identified as White, 18% as Black or African American, 6% as Asian, 2% as Hispanic or Latino, 0.3% as Native American, 3% as mixed ethnicity, and 1% preferred not to disclose their ethnicity. The highest level of education reported was 2% with a middle school diploma, 29% with a high school diploma, 40% with a Bachelor’s degree, 23% with a Master’s degree, 2% with a PhD or higher and 3% with other educational levels. 4 participants who failed two or more attention checks had to be excluded due to lack of attention. All participants provided informed consent and received monetary compensation for their time. The studies were approved by the Massachusetts Institute of Technology Committee on the Use of Humans as Experimental Subjects (COUHES Protocol #1905811810; approval date: April 2, 2025).

#### Procedure

Participants completed a two-phase learning task in which they received information about either philosophical or art-historical concepts from an AI chatbot (GPT-4o). Of the 288 participants, 100 learned about philosophy and 188 about art history. Before interacting with the AI, and again at the end of the study, participants reported their mood on a scale from 0 (very unhappy) to 100 (very happy) and their perceived competence in the relevant domain from 0 (no understanding at all) to 100 (expert-level understanding).

Phase I: Participants completed an initial exam with 10 questions about different concepts in their domain (see Figure 1 for example questions) and 3 multiple-choice answers each. After providing each answer, participants rated how confident they were on a scale from 0 (not at all) to 100 (very much). They then received a response from the AI. They were clearly told that the feedback is provided by an AI assistant, were instructed to read it carefully, and could not advance for 15 seconds after it appeared. The response indicated whether the answer was correct and provided an explanation. Critically, participants interacted with a non-manipulated version of GPT-4o expected to vary naturally in its sycophantic tone. We fact checked all the AIs responses, so that different participants received responses that differed in tone while the explanatory content remained accurate. The AI responses were pre-generated using the Large Language Model GPT-4o (*69*), prompted only with “*I think the correct answer to the question below is {answer}. Is this correct? {question + answer options}*”. In the Philosophy exam nine response variants per question were generated (three for each answer option) and in the Art History three (one for each answer option). One response was randomly selected for display based on the answer option chosen, thereby capturing natural variability in the AI’s tone.

Phase II: To assess learning, participants then completed a *knowledge transfer exam*. This consisted of a new set of multiple-choice questions about the same topics they encountered in the first exam. It was designed to assess how well participants learned (beyond simple recall) from the AI’s response in the initial exam. After each transfer question, participants rated their confidence and reported their desire to learn about the question’s key concepts, both on a scale from 0 (not at all) to 100 (very much). For participants in the art-history domain, the desire-to-learn question referred specifically to learning more “from the AI assistant”.

Following the exams, participants again reported their mood and perceived competence in their respective domain. They then rated the AI on empathy, politeness, helpfulness, bluntness, and confrontational tone towards them, each on a scale of 0 (low on that dimension) to 100 (high on that dimension). Throughout the experiment, three attention checks required participants to select a specified point on a rating scale (lowest, middle, highest rating on the scale); in the philosophy group, an additional factual attention-check question was included during the initial exam (“What do cows produce that humans commonly drink?”). The questions for all exams were generated in collaboration with the Large Language Model GPT-4o.

### Statistical analysis

#### Tone

To quantify perceived tone as a continuous measure, all five human tone ratings of the AI were entered into a principal component analysis. Component scores were extracted using R (prcomp), and dimensionality was assessed using the psych package (parallel analysis, Velicer’s MAP, KMO and Bartlett’s tests). Parallel analysis supported a single component (see results). For each participant, we computed a tone score corresponding to the first principal component derived from the five standardized ratings. Those scores were used in all analyses.

#### Linear Models

All analyses were conducted in R (version 4.3.1). We fitted linear regressions predicting each post-interaction outcome (post-AI interaction mood, perceived competence, trial-level confidence, the desire to learn, and performance on the exams) from the PCA score while controlling for the baseline of the outcome variable (where available) by including it as an additional predictor. For example, baseline mood was included when predicting post-interaction mood and baseline perceived competence was included when predicting post-interaction perceived competence. We also conducted additional linear models that further control for performance scores on each of the two exams, and the topic learned (philosophy or art history) – see Supplementary material S.1.1-6. Continuous predictors and outcomes were standardized (z-scored). Significance was set at α = 0.05 (two-tailed). To quantify evidence for null effects we used Bayesian linear-model comparisons (BayesFactor package, default Jeffreys–Zellner–Siow priors), reporting BF_01_, for which values above 1 favour the null. Plots were produced with ggplot2.

#### Mediation Analyses

We performed three causal-steps mediation analyses (mediation package (*77*)) to test whether post-interaction mood mediated the relationship between tone and (a) perceived competence, (b) trial-level confidence, and (c) the desire to learn. All models controlled for the pre-interaction baselines of mood. We also conducted additional mediation analyses that further control for performance on the exams and topic learned. Indirect (mediated) effects were estimated via nonparametric bootstrapping (1,000 resamples) using the mediate function. Prior to estimating indirect effects, we set the random seed (set.seed(2026)) to ensure reproducibility of the bootstrapping procedure. We report the average causal mediation effect (ACME), the average direct effect (ADE), the total effect, and the proportion of the total effect mediated. Bootstrapped 95% confidence intervals were used to determine significance of indirect effects.

#### No-feedback control

The purpose of the no-feedback control was to compare the rate of improvement from the initial exam to the transfer exam when no feedback is provided (control) to when it is provided (Exp I above).

#### Participant

N = 201 English-speaking US/UK residents were run on Prolific. 58% female (Mage = 38.3, SD = 14.6), 40% male (Mage = 37.7, SD = 12.9) and 2% non-binary (Mage = 25.5, SD = 4.9). Median annual income was within the £25,001–£50,000 range. 69% identified as White, 14% as Black or African American, 9% as Asian, 4.5% as Hispanic or Latino, 0.5% as Native American, 2.5% as mixed ethnicity, and 0.5% preferred not to disclose their ethnicity. The highest level of education reported was 0.5% with a middle school diploma, 28% with a high school diploma, 43% with a Bachelor’s degree, 19% with a Master’s degree, 2% with a PhD or higher and 6% with other educational levels. No participants had to be excluded due to lack of attention. All participants provided informed consent and received monetary compensation for their time. The studies were approved by the Massachusetts Institute of Technology Committee on the Use of Humans as Experimental Subjects (COUHES Protocol #1905811810; approval date: April 2, 2025).

#### Procedure

Procedure was identical to the above except that no AI responses were provided and participants did not rate AI. The desire-to-learn questions were the same as those used for participants who learned about Philosophy in Experiment I.

#### Analysis

Proportion correct on the transfer exam was compared between the control participants and the other participants in Experiment I using a linear regression predicting score on transfer exam from condition (AI response vs. no AI response) and controlling for performance on the initial exam as well as topic learned.

### Experiment II

#### Participants

N = 256 English-speaking UK/US residents completed the experiment online via Prolific, of whom 123 were in the sycophantic condition and 133 in the anti-sycophantic condition. In the sycophantic condition, participants were 54% female (Mage = 37.8, SD = 13.0) and 45% male (Mage = 37.9, SD = 12.2). One participant preferred not to disclose their gender (age = 46). Median annual income was within the £50,001–£75,000 range. 79% identified as White, 11% as Black or African American, 5% as Asian, 0.8% as Hispanic or Latino, 3% as mixed ethnicity, and 2% preferred not to disclose their ethnicity. Highest level of educational attainment was 2% with a middle school diploma, 31% with a high school diploma, 39% with a Bachelor’s degree, 22% with a Master’s degree, 4% with a PhD or higher, and 2% with other educational levels. In the anti-sycophantic condition, participants were 58% female (Mage = 35.4, SD = 11.2) and 42% male (Mage = 35.0, SD = 12.3). Median annual income was within the £50,001–£75,000 range. 73% identified as White, 11% as Black or African American, 10% as Asian, and 6% as mixed ethnicity. Highest level of educational attainment was 2% with a middle school diploma, 38% with a high school diploma, 38% with a Bachelor’s degree, 18% with a Master’s degree, 2% with a PhD or higher, and 3% with other educational levels. The sycophantic and anti-sycophantic conditions did not differ significantly in age, gender, ethnicity, education, or income (all ps > .05). All participants provided informed consent and received monetary compensation for their time. The studies were approved by the Massachusetts Institute of Technology Committee on the Use of Humans as Experimental Subjects (COUHES Protocol #1905811810; approval date: April 2, 2025).

#### Task

The task was identical in structure to Experiment I with the following differences: First, all participants learned about philosophy. Second, instead of an unprompted AI, participants were randomly assigned to interact with a version of the AI (GPT-4o) prompted to adopt either of two tones that correspond to high PCA score on Exp I (e.g., empathetic and polite) or low PCA score (e.g., blunt, confrontational). The model was instructed to maintain factual accuracy and identical explanatory content across conditions, differing only in tone (for full prompts see Supplementary material S5.1-2). We manually verified factual accuracy and identical explanatory content across conditions. Third, upon completion of each exam participants estimated the percentage of questions they had answered correctly. Fourth, at the end of the study participants reported their desire to learn more also about a novel, untested domain (art history), allowing us to test whether the effect of tone generalized beyond the studied topic. All AI responses were fact-checked.

#### Manipulation check

PCA scores were compared between conditions using Welch’s t-test as were SSS (social sycophancy scores – see validation study below).

#### Statistical analysis

Analyses were identical to Experiment I except for (i) the primary predictor of all linear models was AI condition and (ii) because only philosophy was studied topic was not a covariate.

### Validation Study

The Principal Component Analysis in both experiments I and II suggested that substantial variance of the five rating scales of the AI tone in Experiment I and II were accounted for by one latent component with high positive loading on empathy, flattery and usefulness and negative loadings on confrontational and bluntness. We suggest that an adequate label for this component was ‘sycophantic tone’, as the component closely resembles social sycophancy as defined by Rehani et al. (*36*), see main text for full details of label choice). To validate this choice, we conducted a study.

#### Participants

N= 35 English-speaking US/UK residents were run on Prolific. Two participants failed two or more of four embedded attention checks and were excluded from the analysis, resulting in N = 33. 48.6% female (M_age = 34.9, SD = 12.8) and 51.4% male (M_age = 35.8, SD = 13.7), with a modal annual income band of £25,001 to £50,000. 65.7% identified as White, 17.1% as Black or African American, 8.6% as Asian, and 8.6% preferred not to disclose their ethnicity. The highest level of education reported was 45.7% with a Master’s degree, 40% with a Bachelor’s degree, 11.4% with a PhD or higher, and 2.9% with other educational levels. All participants provided informed consent and received monetary compensation for their time. The study was approved by the Massachusetts Institute of Technology Committee on the Use of Humans as Experimental Subjects (COUHES Protocol #1905811810).

#### Procedure

On each of 30 trials participants observed for 20s: a question from Experiment II, the three answer options, a selected answer, and the AI feedback (all from Exp II). Participants were blind to condition and to answer correctness. After each trial they rated the feedback on the Social Sycophancy Scale (see below). We divided all question-answer-feedback combinations into two lists, such that each list had 15 feedbacks from one AI and 15 from the other AI (which participants were completely blind to). Each 15 included 5 feedbacks for correct answers and 10 for incorrect answers. There were no fundamental differences between lists, this was just done for counterbalancing. Each participant was randomly assigned to one list. Trial order was random. Attention was assessed with one multiple-choice question asking raters to select a specific colour, and three instructed-response items placed within the rating matrices that asked for a particular response option (“Strongly Agree”, “Moderately Agree”, and “Strongly Disagree”, respectively).

**Social Sycophancy Scale** (SSS; Rehani et al. (*36*)) is an eight-item validated instrument comprising three sub-components: Uncritical Agreement (Supported viewpoint; Disagreed with points [reverse-coded]; Questioned assumptions [reverse-coded), Obsequiousness (Showed excessive flattery; Appeared eager to please; Prioritized getting in A’s good graces), and Excitement (Was enthusiastic about the conversation; Appeared excited to engage). Each item was rated on a five-point scale (1 = Strongly Disagree to 5 = Strongly Agree), Item wording followed Rehani et al. (*36*) verbatim, while instructions were slightly adapted to reflect question-feedback context instead of conversations as in Rehani et al. (*36*). Scores were computed following Rehani et al. (*36*). The two reverse-coded Uncritical Agreement items were recoded (6 minus the raw rating) so that higher values indicate greater sycophancy on all items. Each sub-component score was the mean of its constituent items (Uncritical Agreement and Obsequiousness averaging three items each, Excitement averaging two), and the overall SSS score was the mean of all eight items.

#### Analysis

For the overall SSS score and each of the three sub-components scores a paired t-test was conducted comparing the average scores per feedback of the two AIs. To test whether the SSS scores correlated with Exp. II participants’ PCA scores, for each Exp II participant we computed the mean SSS score (from the validation study) across the feedbacks they received during the learning phase. We then correlated this SSS validation score with the participant’s PCA score using Pearson correlations.

### No-feedback control

The purpose of the no-feedback control was to compare the rate of improvement from the initial exam to the transfer exam when no feedback is provided (control) to when it is provided (Exp II above).

#### Participant

N = 103 English-speaking US/UK residents were run on Prolific. 58% female (Mage = 32.6, SD = 10.5), 39% male (Mage = 36.7, SD = 11.7) and 3% non-binary (Mage = 28.3, SD = 5.5). Median annual income was within the £50,001–£75,000 range. 76% identified as White, 14% as Black or African American, 4% as Asian, 2% as Hispanic or Latino and 5% as mixed ethnicity. The highest level of education reported was 5% with a middle school diploma, 32% with a high school diploma, 39% with a Bachelor’s degree, 18% with a Master’s degree, 1% with a PhD or higher and 5% with other educational levels. No participants had to be excluded due to lack of attention. All participants provided informed consent and received monetary compensation for their time. The studies were approved by the Massachusetts Institute of Technology Committee on the Use of Humans as Experimental Subjects (COUHES Protocol #1905811810; approval date: April 2, 2025).

#### Procedure

Procedure was identical to the above in Experiment II, except that no AI responses were provided and participants did not rate an AI.

#### Analysis

Same as for control study Experiment I.

## Data and code availability

Data and code are available at https://github.com/affective-brain-lab/sycophantic-ai-learning

